# Alignment-free, multimodal phylogenetic reconstruction with hyperdimensional computing

**DOI:** 10.64898/2026.12.18.775214

**Authors:** Carlos Vigil-Vásquez, Michiel Stock, Damien Devos

## Abstract

Phylogenetic trees describe evolutionary relationships between organisms and support research across biology. Most trees are inferred by aligning one or more molecular markers between organisms. Organisms, however, contain evolutionary information distributed across molecular components that differ in sequence type, structure and function, each differing in evolutionary speed and mode. Combining these components usually requires marker-specific preprocessing and a common correspondence among them, which limits the joint analysis of heterogeneous data. Hyperdimensional computing offers an alternative by representing different data types as high-dimensional vectors that can be combined and compared using a common set of operations. Whether this representation can preserve phylogenetic signal while integrating distinct molecular markers has remained unknown. Here we show that PhyloHD, an alignment-free framework based on hyperdimensional computing, reconstructs phylogenetic trees from unified representations of small-subunit rRNA, large-subunit rRNA and ribosomal proteins. Single-marker reconstructions closely reproduced the broad topology of alignment-based trees. Combining ribosomal components generally increased taxonomic congruence relative to individual components and alignment-based rRNA references, while integrated trees occupied interpretable positions relative to their component trees in phylogenetic tree space. Reconstruction quality and branch support increased with hypervector size, and differences among vector architectures were greatest at low dimensionality, consistent with their expected information capacity. Using this approach, we reconstruct, to our knowledge, the first-of-its-kind pan-ribosomal Tree of Life, recovering the three domains as distinct groups, an association between Archaea and Eukaryota, and monophyly in major bacterial phyla, in a three-domain topology. Because the shared representation is not restricted to ribosomal sequences, PhyloHD provides a route for incorporating other data types and levels of biological organization into system-level phylogenetics.

**Author summary:** Biologists have reconstructed the history of life by comparing the same molecule, often a gene or protein, across many organisms. Organisms, however, are built from interactions between many molecules, each recording part of their evolutionary history. Combining these parts is difficult: it requires finding equivalent molecules across organisms, and different molecule types cannot be compared directly. We developed PhyloHD, a method for reconstructing the evolution of systems made of any molecule. PhyloHD goes from randomness to structure: it assigns large random vectors to molecular building blocks and combines them algebraically into structured representations of molecules and their interactions. Because every molecule ends up in the same space, organisms can be compared directly without alignment, allowing us to study the evolutionary relationships between systems instead of single molecules. We tested PhyloHD on the ribosome, the molecular machine that builds proteins in every cell, combining its two main RNAs and its proteins. Trees built from the combined description generally agreed better with the accepted classification of life than trees from any single part, improved with larger vectors, and reflected the kind of evolutionary signal each part contributed.

## Introduction

### Phylogenetics

Darwin proposed that all living forms descend from common ancestors and that a tree represents their relationships [1]. Reconstructing this Tree of Life (ToL) remains a central goal in biology [2]. The ToL organizes taxonomy, comparative genomics, ecology, and medicine, and phylogenetic methods extend beyond taxonomy to trace pathogen evolution, reconstruct the origin of traits, guide drug discovery, and interpret biodiversity [3]. Sequence databases and their annotation continue to grow, which expands the scale at which ToL reconstruction is possible, while raising curation and computational costs and amplifying systematic error that can produce confidently wrong trees [4].

Most reconstructions use one or a few conserved marker genes, such as 16S ribosomal RNA (rRNA) or a set of universal core genes [5, 6]. Each marker carries only a fraction of the evolutionary signal in a genome, and horizontal gene transfer, incomplete lineage sorting, and rate heterogeneity distort the fraction it carries [7]. A tree estimated from one marker therefore describes solely the history of that marker, not the history of the species [8, 9]. Most techniques require a step aligning corresponding characters, which imposes additional constraints: multiple sequence alignment (MSA) assumes that the linear order of homologous positions is preserved, which rearrangement and horizontal transfer violate, and its accuracy falls when sequence identity is low [10].

Four families of methods use more than one marker. Supermatrix methods concatenate marker alignments and estimate one tree from the concatenation. Supertree methods estimate one tree per marker and combine the estimated trees [11]. Multi-species coalescent summary (MSC) methods estimate one gene tree per marker and combine the gene trees under a model of incomplete lineage sorting; ASTRAL and its successors return the species tree that shares the largest number of quartets with the input gene trees [12]. Alignment-free methods compare sequences through shared subsequences, most often *k*-mers, and establish no positional correspondence between them [10].

The first three families share a conceptual limitation as well as a computational one. Each requires a correspondence between markers before it combines them: supermatrix and supertree methods require a common coordinate system across marker alignments, and MSC methods require each marker to yield a gene tree over a shared taxon set. Structurally heterogeneous markers and markers of different data types satisfy neither requirement. Alignment-free methods remove the correspondence requirement but replace it with two others: most tools accept a single sequence type, and the word length governs the result without a value that is optimal across methods or datasets [13]. All four families also discard the co-evolutionary constraint between components at different levels of biological organization.

System-level, and ultimately organism-level, reconstruction remains an open problem. An organism is a system whose components stand in defined hierarchical relationships, and these relationships carry evolutionary history across organizational levels. Recovering that history calls for the strengths of the four families of phylogenetic reconstruction methods at once: the marker coverage of supermatrix and supertree methods, the tolerance of gene tree discordance of MSC methods, and the freedom from positional correspondence of alignment-free methods. No current framework combines them, because each family represents markers in a form the others cannot consume. We propose to address this problem through the representation itself. If all markers share one representation and can be combined without saturating or overwriting each other’s signal, system-level reconstruction becomes possible. We propose hyperdimensional computing, a brain-inspired computational framework, as such a representation.

### Hyperdimensional computing

Hyperdimensional computing (HDC) models the brain’s associative memory by representing entities as random high-dimensional vectors, called hypervectors. Inference proceeds in three steps: the model maps the smallest units of a problem to random hypervectors, combines these hypervectors into a representation of the target entity, and compares these representations by similarity [14]. Three operations compose hypervectors: bundling aggregates information, binding associates it, and permutation marks it [15]. The hyperspace and the definitions of these operations constitute a vector symbolic architecture (VSA). The Materials and methods section defines each operation formally and describes the hypervector types and encoders used here.

Four properties determine the utility of the representation [14]:

- *hyperdimensionality*: two random hypervectors are dissimilar with high probability and therefore store information independently
- *homogeneity*: one representation admits different data types, so heterogeneous variables occupy a single hyperspace and obey one set of operations
- *holographic representation*: information distributes across all dimensions, and no region carries more information than any other
- *robustness*: hypervectors tolerate noise and partial corruption, which follows from homogeneity and holographic representation

These properties address the obstacles stated above. Homogeneity maps any marker into one hyperspace, where the model computes distances directly and requires no alignment between components. Bundling combines component representations into one system-level hypervector and preserves the contribution of each component. Binding is reversible, so unbinding recovers a component from a system hypervector and isolates its contribution.

HDC has been applied in bioinformatics to genomics [16, 17], genome sketching [18], molecular representation [19, 20], and metagenomic profiling [21]. HDC suits bioinformatics because it is scalable, explainable, multimodal, symbolic, and hierarchical, which allows researchers to represent complex biological systems in a common framework [14]. To our knowledge, no published work has applied HDC to phylogenetic reconstruction. Its homogeneity and robustness should, in principle, allow evolutionary histories to be reconstructed from multiple components of different data types without the restrictions of current methods.

### This work

We introduce PhyloHD, a framework for system-level phylogenetic reconstruction. PhyloHD represents an organism as one hypervector that integrates multiple molecular components rather than as a set of separate sequences. As a proof of concept, we reconstruct a pan-ribosomal ToL in which one hypervector per organism integrates small-subunit (SSU) rRNA, large-subunit (LSU) rRNA, and all ribosomal protein (rProtein) sequences. Each sequence is encoded into hyperspace with a rolling *k*-mer encoder, and the component hypervectors are then combined using hash-table encoding, representing the whole ribosome across its components (Fig 1).

**Fig 1.**
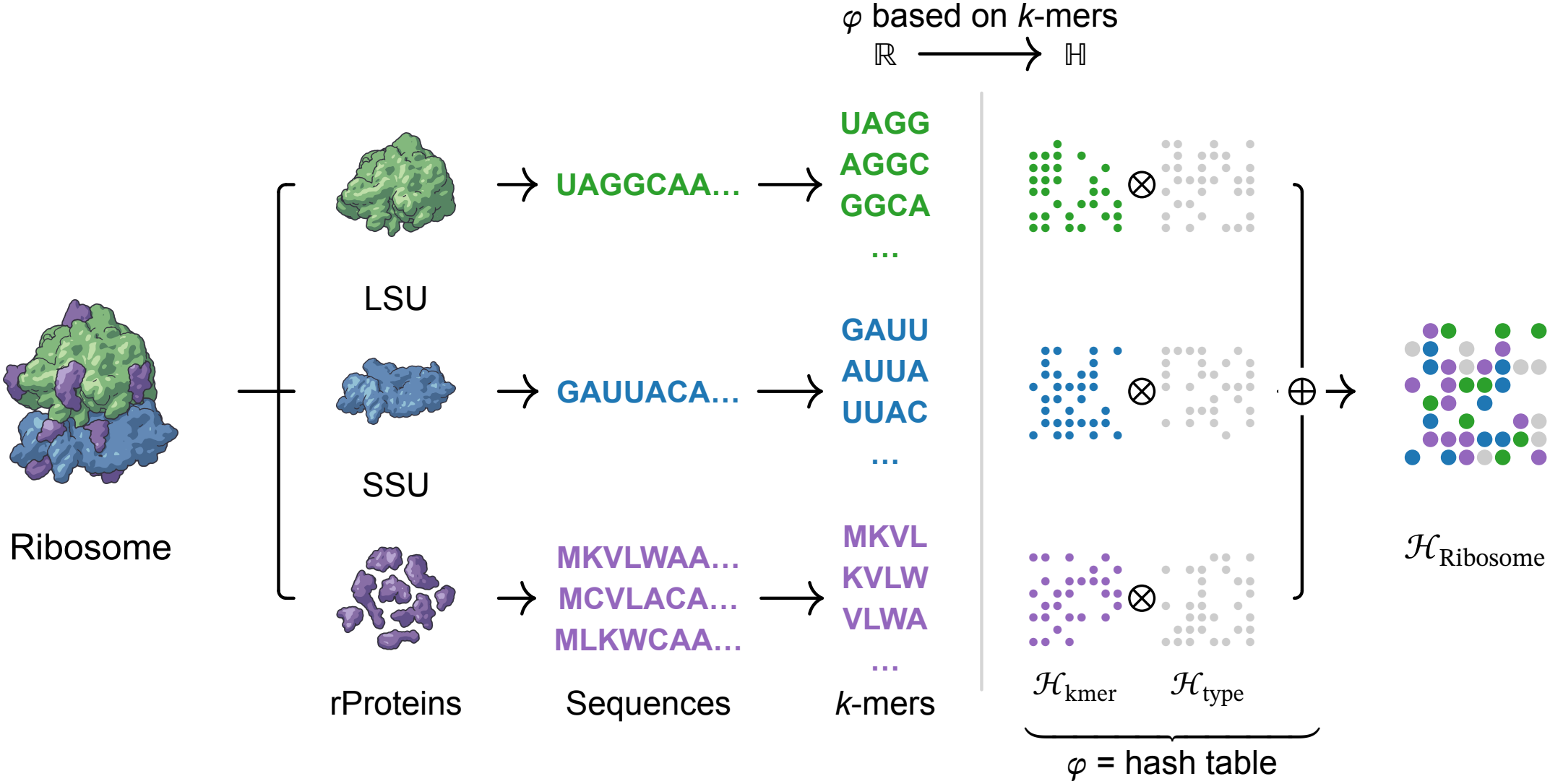
System-level encoding of the ribosome as a hypervector. Each organism’s ribosome is decomposed into its molecular components, i.e., large-subunit (LSU) rRNA, small-subunit (SSU) rRNA, and the set of ribosomal proteins (rProteins), and their sequences are extracted as nucleotide (LSU, SSU) and amino acid (rProteins) strings. Each sequence is mapped from sequence space into the hyperdimensional space H using the *k*-mer encoder, yielding one component-level *k*-mer hypervector per component (H_kmer_; colored grids). Each *k*-mer hypervector is then bound (⊗) to a fixed, component-specific key hypervector (H_type_; gray grids) that tags its molecular origin, and the three bound representations are bundled (⊕) into a single system-level hypervector, H_Ribosome_ (multicolored grid). The resulting H_Ribosome_ integrates all three components into one fixed-dimensional representation that serves as the basis for pairwise distance computation and distance-based tree reconstruction. Multiple rProtein sequences per organism are concatenated prior to encoding.

We report four results. First, a simple sequence encoder based on *k*-mer statistics reconstructs trees topologically similar to those from more computationally demanding MSA-based protocols. Second, HDC algebra combines marker sets into a representation of a macromolecular system, and trees reconstructed from it match or exceed the taxonomic congruence of MSA-based trees. Third, we describe how hypervector parameters and marker fusion affect reconstruction and what this implies for phylogenetic tree space. Finally, we discuss how the protocol extends to other data types, biological systems and problems through the symbolic and algebraic operations of HDC.

## Results

### Single-marker hypervector trees recover known taxonomy

We collected SSU rRNA, LSU rRNA and rProtein sequences from SILVA, UniProt, COG2024 and NCBI for 1,476 representative organisms spanning 3 domains, 11 kingdoms, 76 phyla, 158 classes and 319 orders (Fig A in S1 Text). We encoded these sequences as hypervectors with our rolling *k*-mer encoder and reconstructed phylogenetic trees from them with a distance-based protocol.

Both PhyloHD and MSA reconstructions show a three-domain topology, with archaeal and eukaryotic clades as sisters and all major bacterial clades recovered as monophyletic (Fig 2, panels A–C). The main differences between our reconstructions and the MSA reference lie in branch lengths, especially near the root and at the split between Bacteria and the archaeal-eukaryotic lineage. The PhyloHD tree also places the Bacteroidota phylum closer to that split than the MSA tree does (Fig 2, panel E).

**Fig 2.**
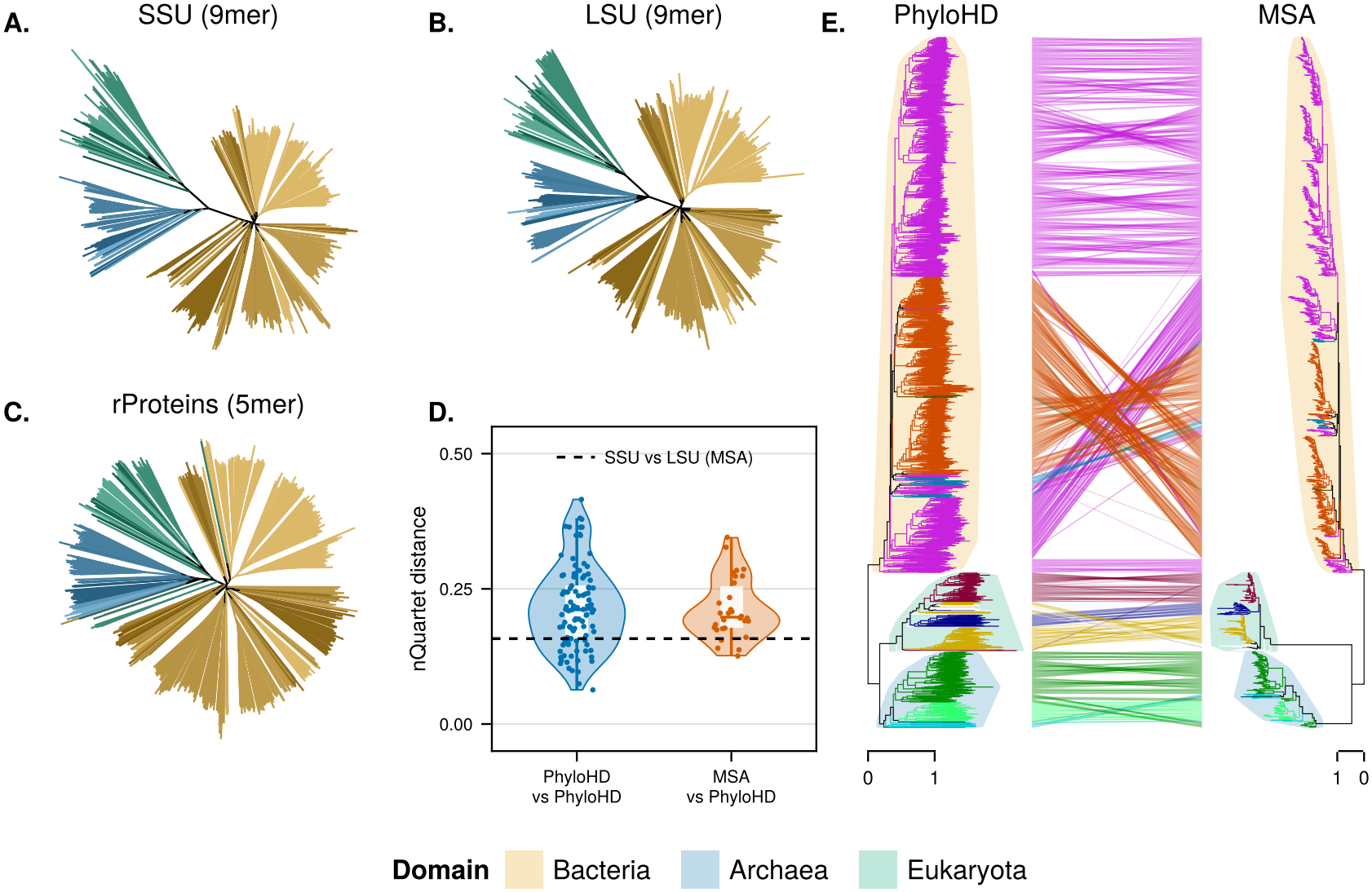
Topological comparison of PhyloHD and MSA-based reconstructions. (A–C) Unrooted radial phylograms inferred with PhyloHD for the three individual markers using the MAP-T VSA and 10K-dimensional hypervectors (SSU rRNA, 9-mer; LSU rRNA, 9-mer; ribosomal proteins, 5-mer), with tips colored by domain (Bacteria, orange; Archaea, blue; Eukaryota, green), shaded by phylum. (D) Distribution of pairwise normalized quartet distances (nQuartet) among single-marker MAP-T 10K PhyloHD reconstructions (blue) and between MSA and PhyloHD reconstructions (orange), shown as violin plots with overlaid boxplots and individual points. The dashed horizontal line indicates the normalized quartet distance between the two MSA references (SSU vs LSU). (E) Tanglegram comparing the PhyloHD (left) and MSA (right) SSU trees, with branches colored by kingdom and shaded clades denoting the major domains; connecting lines highlight topological concordance and rearrangements between methods.

We first compared all single-marker MAP-T reconstructions at 10K dimensions with the MSA reference trees. The mean normalized quartet distance between PhyloHD and MSA reconstructions (Fig 2, panel D) was 0.213 ± 0.055, compared with 0.215 ± 0.077 among PhyloHD reconstructions and 0.158 between the two MSA trees. PhyloHD–MSA distances are comparable to both the PhyloHD–PhyloHD spread and the MSA–MSA baseline, indicating that discordance between alignment-free and alignment-based trees is of similar magnitude to the topological variation observed within each approach.

The PhyloHD encoder is faster and uses less memory than a naive *k*-mer encoder [21] at every hypervector and *k*-mer size tested (Fig B in S1 Text). Its encoding time barely changes with *k*-mer size at any dimensionality. This follows from the rolling update, whose execution time and memory allocation depend only on sequence length and hypervector dimensionality, not on k. The procedure can also be parallelized.

### Combining ribosomal components improves phylogenetic congruence

A central question is whether integrating SSU, LSU, and ribosomal proteins into one representation recovers taxonomic signal that no single component carries on its own. To test this, we measured congruence with NCBI Taxonomy across marker sets and VSA configurations with two metrics (see Materials and methods). The *monophyly* score is the percentage of organisms whose phylum is recovered as a monophyletic clade, so each phylum counts in proportion to its size. The *percentage of agreement* counts the group-membership corrections needed to make every taxonomic group a clade, scaled to [0,1] so that 1 means every group is already a clade. We computed both metrics over the full parameter grid of VSA, hypervector dimensionality and *k*-mer size (Table B in S1 Text). Fig 3 shows their distributions by dimensionality and marker set.

**Fig 3.**
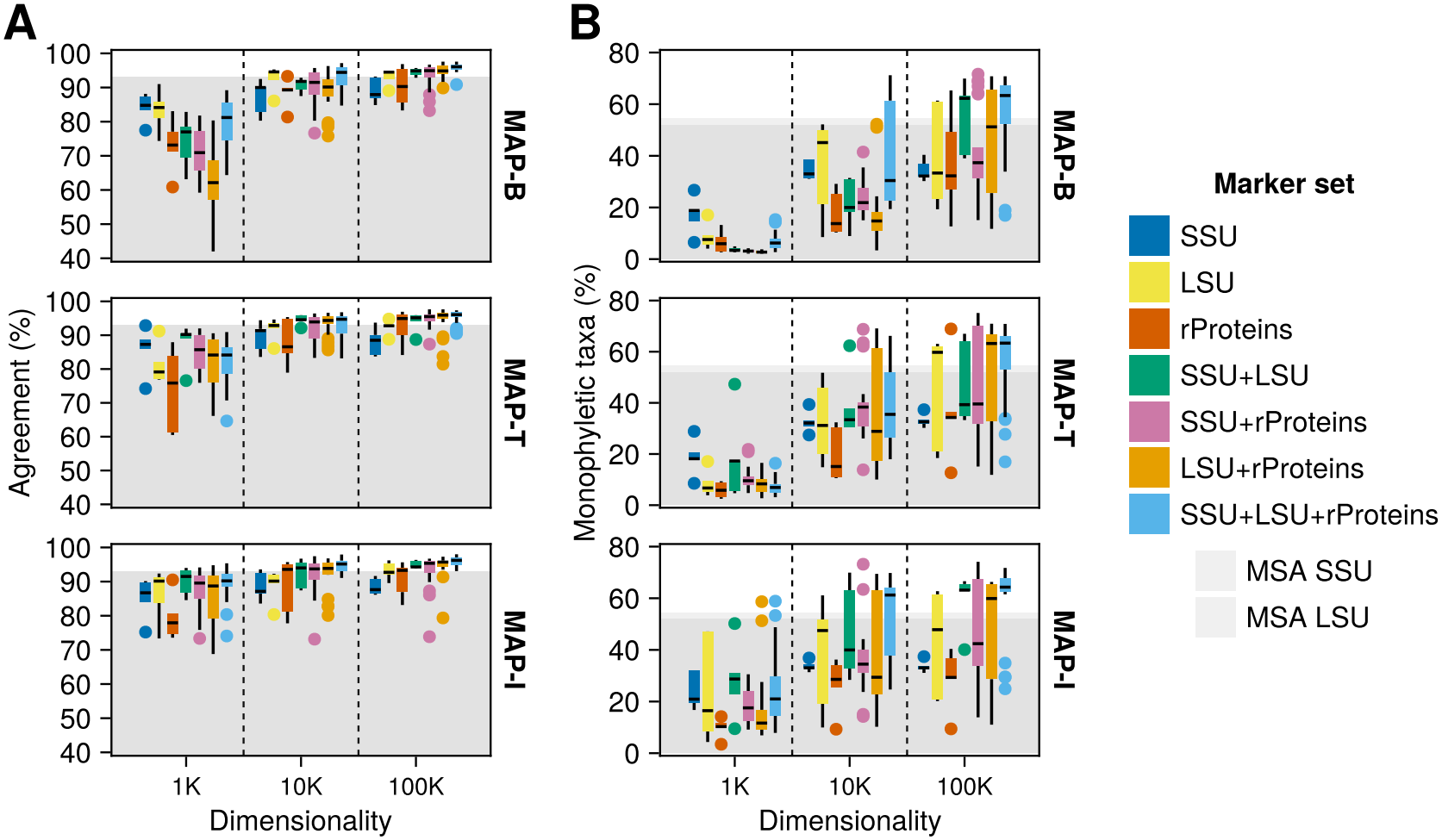
Effect of marker set, VSA method, and dimensionality on taxonomic agreement and monophyly. (A) Percentage agreement with the NCBI reference taxonomy and (B) percentage of organisms in monophyletic phyla, for seven marker set configurations (SSU, LSU, rProteins, and their pairwise and three-way bundles; colors) at three dimensionalities (1K, 10K, 100K) and three VSA methods (MAP-B, top; MAP-T, middle; MAP-I, bottom). Boxes represent the interquartile range (IQR), with the median shown as a horizontal bar; whiskers extend to 1.5× IQR and individual points denote outliers. Dotted and dashed horizontal lines indicate the values obtained from MSA-based reference trees for SSU and LSU, respectively.

Both metrics improve substantially from 1K to 10K dimensions across all marker sets and VSA methods. Agreement largely plateaus between 10K and 100K, while monophyly continues to show modest gains at 100K for several configurations. Variability also narrows at higher dimensionalities, indicating that the increased information capacity of the hypervectors makes reconstructions more consistent.

Individual markers generally underperform multi-marker reconstruction, particularly at low dimensionality, and rProteins alone show the lowest agreement and monophyly at 1K but improve substantially as dimensionality increases. At 100K, most configurations reach over 90% agreement with NCBI taxonomy, closely approaching or exceeding the MSA baselines, and the three VSA methods converge to similar performance, indicating that VSA choice matters less once dimensionality is sufficient.

The monophyly score is a more stringent criterion, reaching 35–65% at 100K and lower values at lower dimensionality. The two- and three-marker reconstructions, particularly the three-way SSU+LSU+rProteins combination, perform best and approach or exceed the MSA baselines, though wider IQRs indicate that this metric varies more across parameter settings than agreement does.

Together, these results show that at sufficient dimensionality, marker fusion allows the alignment-free approach to match or surpass alignment-based inference, whereas at low dimensionality all configurations fall well below the MSA baselines.

### Reconstruction parameters structure the phylogenetic tree space

The parameter grid used in this analysis produces hundreds of trees, which raises the question of whether these represent arbitrary variations or whether parameter choice structures the space of recovered topologies in some interpretable way. To investigate this, we reconstructed phylogenetic tree spaces for each VSA parameter combination. Here, we divided the grid into nine panels, one for each combination of VSA and hypervector dimensionality. Within each panel, we calculated all pairwise normalized Robinson–Foulds (RF) distances among 95 PhyloHD trees and the two MSA controls, then embedded the resulting distance matrix in two dimensions using classical multidimensional scaling (MDS). Marker composition provided the recurring organization within these fixed VSA and dimensionality panels: single-marker reconstructions occupied the vertices of an approximate simplex, pairwise fusions generally lay between their component markers, and three-way fusions occupied its interior (Fig 4).

**Fig 4.**
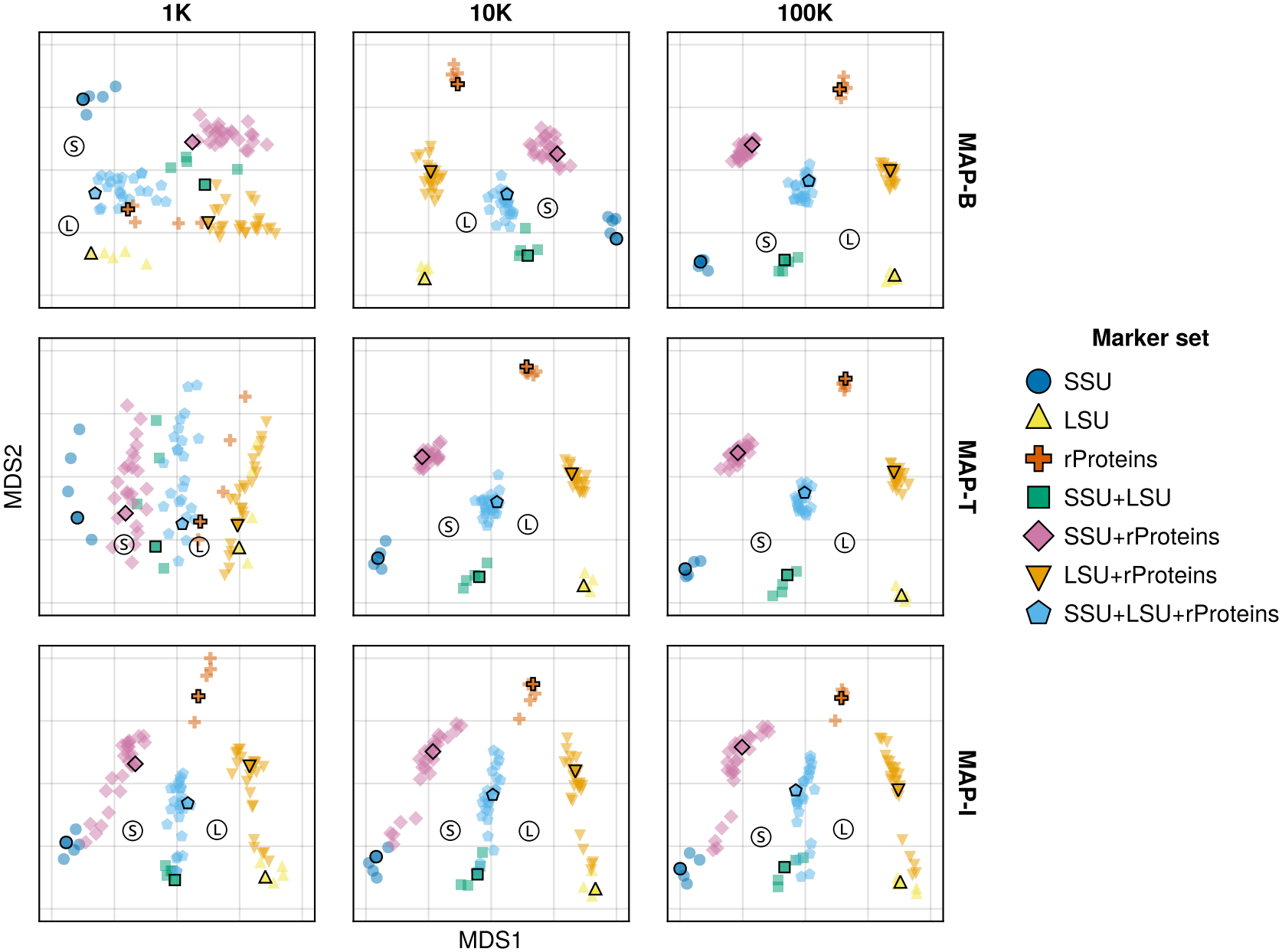
Phylogenetic tree space of the explored parameters. MDS embedding, points colored by marker set, stratified by VSA and dimensionality, with MSA-based trees shown as circled S and L for SSU and LSU, respectively. Within each marker set, VSA, and dimensionality combination, the outlined symbol marks the representative tree, defined as the observed tree with the smallest mean normalized RF distance to the other trees in its group.

Separation by marker set was modest overall, with a mean silhouette coefficient of 0.078 ± 0.075, but followed a consistent ordering: SSU+LSU (0.027 ± 0.064) < SSU+rProteins (0.051 ± 0.074) < LSU+rProteins (0.075 ± 0.097) ≈ LSU (0.085 ± 0.061) < three-way (0.097 ± 0.097) < SSU (0.124 ± 0.068) ≈ rProteins (0.128 ± 0.088) (Table D in S1 Text). Three-way reconstructions were also more similar to one another than to single-marker reconstructions, with mean within-group RF distance (0.456 ± 0.181) < mean three-way-to-single distance (0.574 ± 0.106). Their distances to SSU (0.579), LSU (0.569), and rProteins (0.575) were approximately equal, indicating that three-way fusion reconstructions lie near the barycenter of the approximate simplex seen in the tree spaces (Table C in S1 Text).

Dimensionality determined how clearly this marker-derived geometry emerged. Averaged across VSAs, the variance represented by the first two MDS axes increased from 9.6 ± 4.2% at 1K to 21.4 ± 8.6% at 10K and 31.3 ± 6.8% at 100K. Over the same range, the mean silhouette coefficient increased from 0.002 ± 0.021 to 0.076 ± 0.042 and 0.155 ± 0.054, while mean within-marker RF dispersion decreased from 0.676 ± 0.121 to 0.443 ± 0.080 and 0.348 ± 0.051. The ratio of within-three-way to three-way-to-single RF distance likewise fell from 0.948 ± 0.065 at 1K to 0.588 ± 0.023 at 100K (Table E in S1 Text). Marker groups therefore overlapped extensively at 1K but became more compact and distinct as dimensionality increased. This pattern is consistent with bundling saturation obscuring marker-specific signal in smaller hypervectors.

VSA normalization shifted the dimensionality at which this structure became visible. At 1K, the first two axes represented 6.3% of the variance for MAP-B, 8.2% for MAP-T, and 14.4% for MAP-I; the corresponding silhouettes were −0.022, 0.010, and 0.019. At 10K, MAP-T and MAP-I had equal silhouettes (0.100) and both exceeded MAP-B (0.027). By 100K, MAP-T and MAP-I converged in represented variance (35.5% ≈ 34.9%), although MAP-T had the larger silhouette (0.202 > 0.167); both remained above MAP-B (23.5% variance and silhouette 0.097). Averaged across dimensionalities, within-marker RF dispersion followed MAP-B (0.579) > MAP-T (0.466) > MAP-I (0.422). Retaining more information from the component accumulator therefore recovered structured tree space at lower dimensionality, whereas increasing D reduced the difference between MAP-T and MAP-I (Tables E and F in S1 Text).

In all MAP-I tree spaces, the combined marker sets form a graded series between their components and spread further across tree space than in the bipolar and ternary variants. Manual examination of the trees shows that the position of a fused tree depends on how much noise each component contributes. When a bundled component adds noise to the reconstruction, the fused tree lies closer to the other components and farther from the noisy one. A VSA with higher information capacity therefore yields a more expressive tree space that can be interpreted geometrically.

Together, these results show that the recovered tree space is structured rather than arbitrary at higher information capacity. Marker composition defines a recurring geometry in which pairwise fusions interpolate between their components and three-way reconstructions form a cohesive group that remains similarly distant from each single-marker reconstruction, rather than collapsing toward one dominant marker.

Increasing dimensionality reduces within-marker dispersion and strengthens separation among marker sets, while VSA normalization determines how early this structure emerges. MAP-I retains the clearest organization at low dimensionality, whereas MAP-T and MAP-I converge as dimensionality increases.

Marker fusion therefore preserves complementary topological signals, while hypervector capacity controls how reliably that structure survives reconstruction.

### Marker fusion and hypervector dimensionality improve branch support

Agreement with an established taxonomy shows that a reconstruction recovers the expected groups, but not how strongly the data support them. We therefore tested whether the two factors that improved congruence, hypervector dimensionality and the fusion of ribosomal markers, also increased branch support. We estimated support with a *k*-mer bootstrap of 100 replicates. For each replicate, we resampled the *k*-mers of every sequence with replacement, re-encoded the hypervectors, and reconstructed a tree. We restricted this analysis to MAP-I, which had the highest mean phylogenetic congruence (Fig 3), using the representative medoid tree for each dimensionality and marker set combination explored (Fig 4, highlighted markers). For each reconstruction, we report the mean branch support, the proportion of internal branches with support below 70% and at or above 70%, 90%, and 95%, and the relationship between mean branch support and the congruence metrics. These summaries allow comparison across all seven marker sets and three dimensionalities (Fig 5).

**Fig 5.**
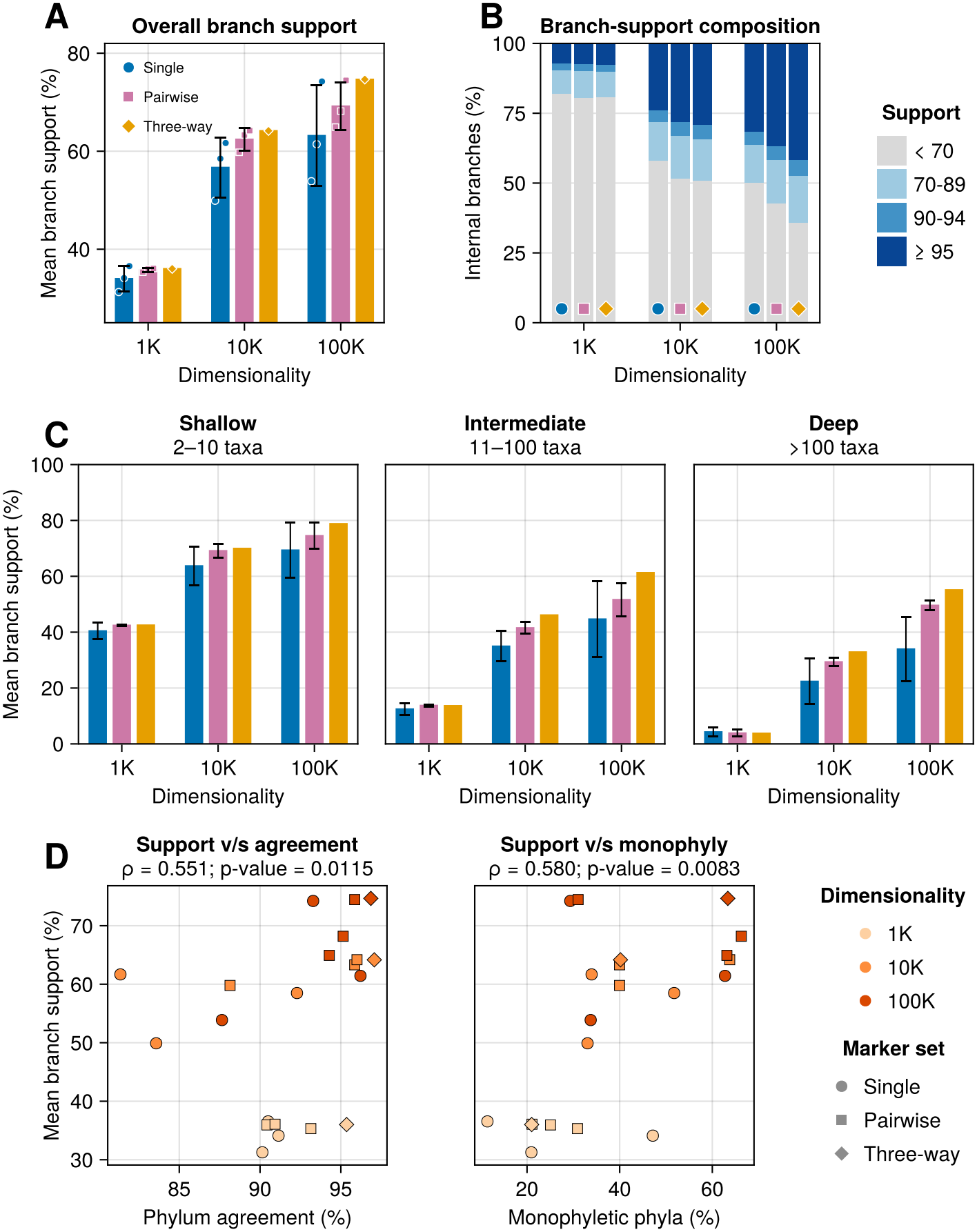
Branch support of pan-ribosomal reconstructions as a function of dimensionality, marker bundling, and clade depth. (A) Mean branch support (%) across three dimensionalities (1K, 10K, 100K) for single-marker (blue), pairwise-bundle (pink), and three-way-bundle (orange) reconstructions. Bars show the mean, error bars the range, and individual points the constituent reconstructions. (B) Composition of internal branches by bootstrap support category (< 70, gray; 70–89, light blue; 90–94, medium blue; ≥ 95, dark blue), shown as stacked bars for each marker configuration (circle, single; square, pairwise; diamond, three-way) at each dimensionality. (C) Mean branch support stratified by clade depth (shallow, 2–10 taxa; intermediate, 11–100 taxa; deep, >100 taxa) across dimensionalities and marker configurations, colored as in panel A. (D) Mean branch support plotted against phylum-level taxonomic agreement (left) and against the percentage of organisms in monophyletic phyla (right); points are colored by dimensionality and shaped by marker configuration. Spearman’s rank correlation coefficient (ρ) and associated p-value are reported for each relationship.

Branch support increased with dimensionality for every marker configuration, from a mean of 35% at 1K to 60% at 10K and 67% at 100K (Fig 5, panel A). Marker fusion also improved support at each dimensionality. Three-marker fusion had the highest mean support, followed by pairwise fusion and single markers. These differences were largest at 10K and 100K and minimal at 1K. The distribution of support among internal branches showed the same pattern (Fig 5, panel B). At 1K, few branches had support of at least 95%, and most had less than 70% support. At 100K, more than half of the internal branches in trees built from bundled markers had support of at least 70%. Support also varied with clade depth (Fig 5, panel C). Shallow clades containing 2–10 taxa had the highest support, whereas deep clades containing more than 100 taxa had the lowest. Even so, deep-clade support increased with both dimensionality and bundling, reaching about 55% for three-marker bundles at 100K compared with nearly zero at 1K. Mean branch support correlated positively with phylum-level taxonomic agreement (ρ = 0.551, p = 0.0097) and with the phylum-level monophyly score (ρ = 0.580, p = 0.0067; Fig 5, panel D). Thus, the higher support in high-dimensional bundled reconstructions corresponded to greater taxonomic agreement.

### Pan-ribosomal Tree of Life

The pan-ribosomal ToL (Fig 6) recovers Bacteria, Archaea, and Eukaryota as three distinct clusters, with Archaea and Eukaryota joined by a single highly supported internal edge to the exclusion of Bacteria. This three-domain topology is expected given our data and method. Sparse sampling of Asgardarchaeota and a representation that does not model compositional or across-site heterogeneity both make a two-domain topology difficult to recover [22].

**Fig 6.**
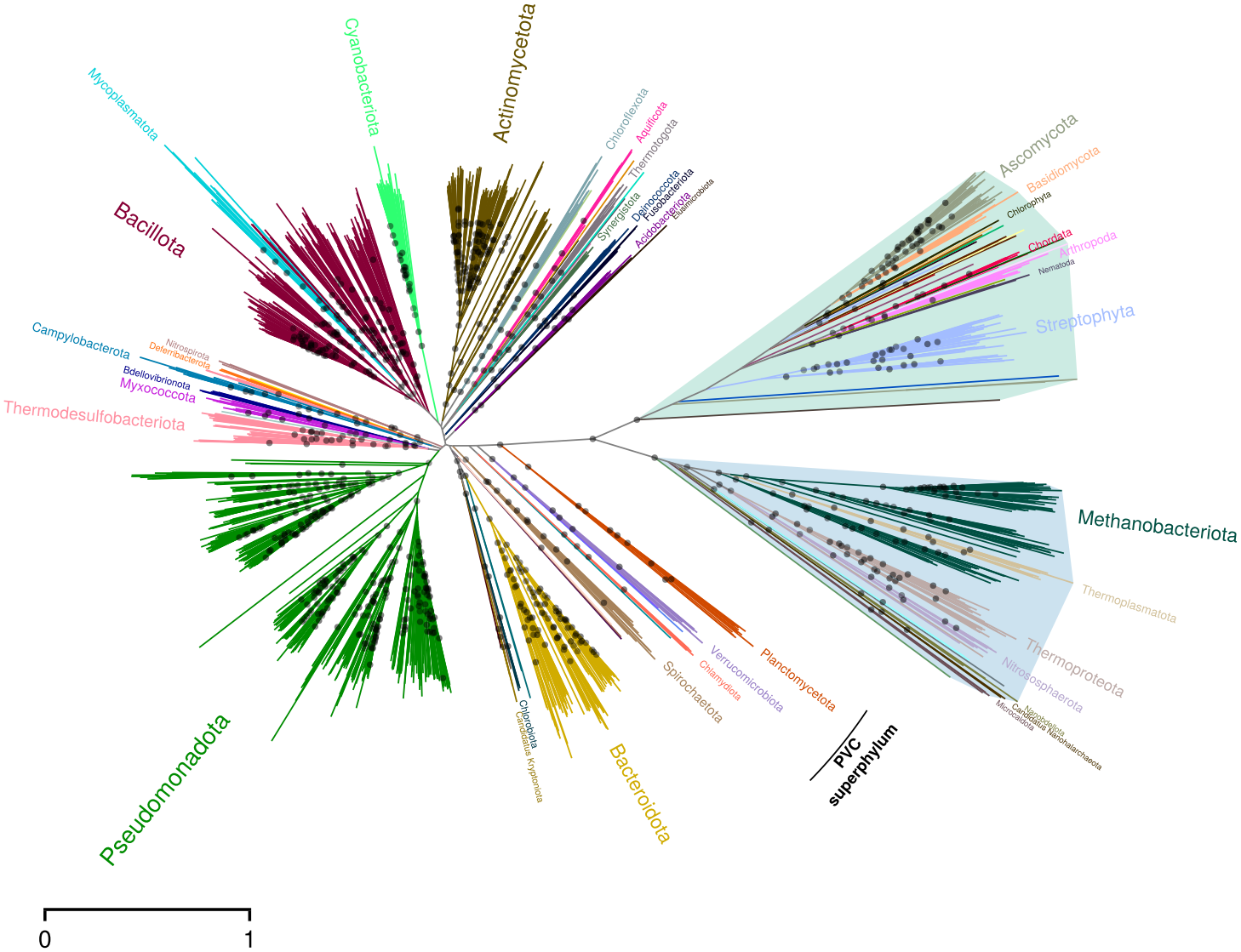
Pan-ribosomal Tree of Life. Unrooted representation of the NJ tree reconstructed with PhyloHD from hypervectors bundling SSU rRNA, LSU rRNA and ribosomal proteins (MAP-I, D = 100K, k = 16, 16 and 5, respectively), with branch support estimated from 100 *k*-mer resampling bootstrap replicates. Branches are colored by phylum, with circles marking bootstrap support greater than 70%. Background colors indicate domains, with Eukaryota in green and Archaea in blue. Branches without a background correspond to Bacteria.

Within Bacteria, 39 of 44 phyla are recovered as monophyletic, with a mean support of 97.3% for the branches that define them. The trend persists in Archaea and Eukaryota, with 7 of 10 (mean support 100%) and 17 of 22 (mean support 87.7%) phyla recovered as monophyletic, respectively. These are counts of phyla, 63 of 76 in total (82.9%). The monophyly score of the same tree weights each phylum by its number of organisms and is lower (63.3%; Table G in S1 Text), because the 13 non-monophyletic phyla together contain 36.7% of the organisms. The five non-monophyletic bacterial phyla mostly reflect taxonomic boundaries that genome-based phylogenies draw differently: Mycoplasmatota nests within Bacillota [23], Thermomicrobiota within Chloroflexota [24] and *Thermosulfidibacter* within Aquificota [25], while hyperthermophilic Thermodesulfobacteria [26] group with Campylobacterota, likely through G+C attraction [27]. For Archaea, Methanobacteriota is paraphyletic because Thermoplasmatota nests within it [28], and Thermoproteota and Nitrososphaerota each lose one deep-branching member, *Ca.* Korarchaeum and *Ca.* Caldarchaeum, respectively, both originally described as separate phyla [29, 30]. Finally, each of the five non-monophyletic eukaryotic phyla is broken by one to three taxa, including the fast-evolving tunicate *Ciona* [31], consistent with sparse sampling of divergent lineages [32].

Four results from our reconstructions are worth highlighting: (i) Mycoplasmatota branches from within Bacillota, in agreement with genome-based taxonomy [5, 33]. This phylum is often misplaced toward the base of prokaryotic trees as a long-branch artifact of its reduced, AT-rich genome, so its placement here indicates that our fused representation does not simply track composition at this depth. (ii) Two inter-phylum groupings are recovered: Chlorobiota and *Ca.* Kryptoniota fall adjacent to Bacteroidota within FCB, and Myxococcota, Bdellovibrionota and Thermodesulfobacteriota form a coherent neighborhood with Campylobacterota and Deferribacterota. (iii) The PVC lineages (Planctomycetota, Verrucomicrobiota, and Chlamydiota) are recovered as adjacent but non-monophyletic. (iv) Within Archaea, Thermoproteota and Nitrososphaerota are adjacent, consistent with TACK, and the DPANN lineages cluster together, although DPANN monophyly and the archaeal root both remain unresolved [34], and a genome-reduced, fast-evolving group of this kind is also the most susceptible to compositional attraction. Within Eukaryota, Fungi (Ascomycota + Basidiomycota) and Metazoa (Chordata + Arthropoda + Nematoda) are each recovered as clades.

Our Tree of Life also has limitations. Because our pan-ribosomal representation is based on *k*-mer profiles, which are sensitive to compositional signal, we *a priori* expect some loss of resolution at deep nodes. First, we observe a series of clades proximal to the Actinomycetota-Bacillota-Cyanobacteria region comprising Chloroflexota, Aquificota, Thermotogota, Synergistota, Deinococcota, Fusobacteriota, Acidobacteriota and Elusimicrobiota. Reference phylogenies distribute these eight phyla across all four bacterial kingdoms [33, 35]. We suspect that this grouping is an artifact of the compositional extremes in our dataset combined with the limits of a *k*-mer profile representation. Hyperthermophilic Aquificota and Thermotogota, together with Deinococcota and thermophilic Chloroflexota, have rRNA stems whose G+C content is elevated as an adaptation to high optimal growth temperature [27], whereas Fusobacteriota are strongly AT-biased. Additionally, sparse sampling of these phyla in our dataset provides no intervening taxa to break the attraction [32]. Several displacements follow from this artifact. First, Aquificota fall outside the Aquificota-Campylobacterota-Deferribacterota (ACD) neighborhood [33] and into the artifact clade described above. Second, Acidobacteriota should lie next to Nitrospirota and Myxococcota [33]; that neighborhood is present in our tree, but Acidobacteriota is not part of it. Both cases indicate artifacts rather than genuine alternative topologies, with signatures of attraction that reflect the resolving power of the representation and the taxon sampling of the dataset [32]. Third, the intrusion of Aquificota, Thermotogota, Acidobacteriota and Elusimicrobiota disrupts Terrabacteria [36]. Finally, Viridiplantae is not recovered, with Chlorophyta placed between Fungi and Metazoa rather than with Streptophyta [37]. We attribute this to expansion segments in eukaryotic LSU rRNA, which are expected to dominate the LSU *k*-mer profile at the expense of the conserved core [38]. SSU and LSU rRNA and ribosomal proteins remain the standard markers for deep phylogenetic inference [39]; the limitation identified here lies in the sequence representation.

## Discussion

Phylogenetic reconstruction has historically been constrained by the need to choose a single representational modality: a marker gene, a concatenated alignment, or a consensus of individual gene trees. This constraint is not biological but computational: organisms evolve as integrated systems, yet our methods have required reducing them to sequences that must be conserved and can be aligned. PhyloHD shows that this constraint can be relaxed by leveraging the algebraic properties of hyperdimensional computing to represent organisms as integrated, system-level hypervectors. We tested this idea in a deliberately simple setting: a single *k*-mer encoder applied to the three molecular components of the ribosome. Even with this encoder, the integrated representation recovered the three domains and most phyla as monophyletic groups, and, as we discuss below, its remaining errors trace mainly to the encoder rather than to the integration of components. We therefore view these results as a first demonstration, which we expect to improve as encoders designed for phylogenetic inference are developed.

The reconstructions presented here are a direct consequence of three properties of the HDC paradigm. The homogeneity property, i.e., the capability of mapping heterogeneous data types into a shared vector space governed by the same algebraic operations, is what makes the integration of rRNA and ribosomal protein sequences into a single hypervector tractable without requiring a common alignment coordinate system. The holographic distribution of information across all dimensions of a hypervector provides natural robustness to incomplete annotations: a partially populated ribosome hypervector still carries useful phylogenetic signal because no single dimension is uniquely responsible for any component. Finally, the algebraic structure of binding and bundling preserves the identity of individual components within the integrated representation, opening the door to interpretability via unbinding, a property we discuss further below.

These properties also made the integration itself simple in practice. Each component was encoded independently with the same *k*-mer encoder, and the ribosome hypervector was formed by binding each component to a fixed key hypervector and bundling the results. Ribosomal proteins entered the representation as a single set whose size varied between organisms, with no orthology assignment or per-protein alignment, steps that an alignment-based equivalent would require before constructing a supermatrix. The reconstruction pipeline was the same for one, two, or three components. The resulting trees also behaved predictably in tree space (Fig 4): single-marker reconstructions occupied the vertices of an approximate simplex, pairwise fusions generally lay between their two components, and three-way fusions were nearly equidistant from the SSU, LSU, and rProtein trees rather than collapsing toward a single dominant marker. Combining components therefore preserved their topological signal in an interpretable way, which suggests that further components can be added through the same construction.

In this first demonstration, pan-ribosomal reconstruction generally outperformed single-marker baselines at sufficient dimensionality, despite using a simpler distance metric than traditional phylogenetics. Whereas MSA-based reconstruction relies on substitution models that explicitly account for the mutational process, the HDC distance employed here is a purely empirical log-transformed similarity. That a model-free approach can match or exceed the MSA baseline at the phylum level suggests that the co-evolutionary information distributed across the components of the ribosome carries phylogenetic information that compensates for the absence of an explicit evolutionary model. This interpretation is consistent with established evidence that rRNA and ribosomal proteins have co-evolved over the history of life, with co-evolutionary signatures distinguishing the three domains [38, 40].

Representing organisms as system-level hypervectors also places PhyloHD in a distinct position relative to existing alignment-free and phylogenomic methods. Alignment-free approaches based on *k*-mer sketches [41, 42] share with PhyloHD the avoidance of multiple sequence alignment, but operate on single sequences and do not natively support the integration of heterogeneous data modalities.

Concatenated supermatrix methods [5] and coalescent-based species tree methods [12] do integrate multiple markers, but require a consistent set of orthologs to be identified and aligned across all taxa under study. Missing or misannotated markers must either be imputed, padded with gaps, or excluded from the analysis, and the set of usable markers is bounded by the intersection of what is well-annotated across the dataset. PhyloHD relaxes this requirement: because information is distributed holographically, a partially populated hypervector still carries phylogenetic signal, and organisms with incomplete annotations can be included in the analysis without imputation or exclusion. The set of markers integrated into a PhyloHD representation is therefore bounded by the union of what is available across the dataset rather than the intersection, a meaningful difference when scaling to taxa with uneven annotation depth.

The current implementation has clear limitations, and our results indicate that most of them come from the representation rather than from the integration of components. Reconstruction quality depended consistently on the information capacity of the hypervectors. Increasing dimensionality from 1K to 100K raised mean branch support for every marker set, from 35% to 67% on average (Fig 5), brought most configurations above 90% agreement with the NCBI taxonomy (Fig 3), and reduced the dispersion among trees built from the same marker set (mean normalized RF distance from 0.676 to 0.348; Fig 4). VSAs that retain more information during bundling reached this structure at lower dimensionality, with MAP-I showing the clearest tree-space organization at 1K. The deepest bipartitions, the weakest part of the reconstructions, followed the same trend: support for clades with more than 100 taxa was close to zero at 1K and reached about 55% for three-way fusions at 100K, which remains low. The topological errors in the pan-ribosomal ToL point to the same source. The grouping of Aquificota, Thermotogota, Deinococcota, Chloroflexota, and Fusobacteriota, among others, the placement of Thermodesulfobacteria with Campylobacterota, and the separation of Chlorophyta from Streptophyta all match known sensitivities of *k*-mer profiles to base composition and to the expansion segments of eukaryotic LSU rRNA. They do not match known problems with the ribosomal markers themselves, which remain standard for deep phylogenetic inference [39], and the placement of Mycoplasmatota within Bacillota shows that the fused representation is not dominated by composition at every depth. A related limitation is saturation: bundling long rRNA sequences or large sets of ribosomal proteins into a fixed number of dimensions reduces the contribution of each *k*-mer [43]. Saturation can be reduced either by increasing dimensionality, as shown here, or by using VSAs with a higher theoretical information capacity, at the cost of longer encoding and reconstruction times. The choice of VSA and dimensionality therefore lets researchers trade computation time for capacity according to the scale and complexity of the intended reconstruction. Neither option removes saturation entirely, so it bounds how much information a single hypervector can hold regardless of the encoder. Together, these observations indicate that the *k*-mer encoder, rather than the integration of components, is the main constraint on the reconstructions presented here, and that improving the representation is the most direct route to better trees. We outline two such improvements below.

The first of these concerns the sequence encoder. The *k*-mer encoder used in this study is deliberately simple, prioritizing demonstration of the framework over optimization of the encoding strategy. More sophisticated encoders are likely to yield substantial improvements in resolution, particularly at deep nodes where the current encoder underperforms. Prior work on biological sequence encoding in HDC offers a useful starting point. HyperGen [18] uses hyperdimensional vectors for genome sketching, GenieHD [44] represents DNA sequences via multi-*k*-mer composition for pattern matching, BioHD [16] encodes protein sequences at the codon level, and HDNA [17] applies HDC to DNA sequence alignment. While these efforts demonstrate the feasibility of HDC-based sequence representation, the field is still young and has not yet converged on encoding strategies optimized for phylogenetic inference specifically. To our knowledge, none of the existing methods addresses the encoding of evolutionary information directly into the basis hypervectors or the sequence representation. Beyond sequence-specific encoders, the broader HDC literature offers a rich theoretical foundation that could be adapted to improve phylogenetic representation. Strategies for incorporating positional information, encoding continuous values, and integrating prior knowledge via random projection [45] have been developed in other application domains and could be readily adapted to biological sequences. Exploring these strategies systematically is outside the scope of the present proof of concept, but represents a clear and tractable direction for the next iteration of the framework.

A second improvement is to incorporate evolutionary modeling. The distance used here is a log-transformed similarity with no substitution model, so our results are best read as a lower bound on what this representation can achieve. Combining it with evolutionary models would align PhyloHD with current practice in phylogenetics. We hypothesize that incorporating evolutionary priors into the HDC framework, for instance by encoding substitution matrices into the basis hypervectors via random projection [45], re-deriving classical substitution models as weighted bundling operations [46], or employing custom distance metrics to incorporate evolutionary rates, would improve on the results presented here.

Beyond these improvements in reconstruction quality, the algebraic structure of HDC opens possibilities that are not available to traditional phylogenetic methods. Because binding is a reversible operation, individual components can in principle be unbound from a system-level hypervector and their independent contributions to phylogenetic distances measured directly. While we do not exploit this capability in the present work, it suggests a principled approach to assessing which molecular components drive phylogenetic signal at different taxonomic depths. More speculatively, the same algebraic structure suggests a route to ancestral state reconstruction grounded in hypervector geometry rather than probabilistic inference over a substitution model. Given a tree topology and hypervectors representing extant organisms, one could in principle reconstruct internal node hypervectors via bundling operations along the tree, providing a geometric proxy for ancestral organisms that could be queried, decomposed, or compared to extant taxa. We leave both component-wise interpretability and HDC-based ancestral reconstruction as directions for future work.

The ribosome was chosen as a proof-of-concept system because it is universal, well-annotated, and historically central to phylogenetic inference [38]. The framework itself, however, is not specific to the ribosome, and can be extended along two axes: modality and scale.

Along the modality axis, additional data types can be incorporated by developing appropriate encoders. The homogeneity property of HDC is what makes this extensible: by mapping any data type into the same hyperspace under the same algebraic operations, it becomes possible to combine traditional phylogenetic data with representations derived from the recent wave of foundation models and representation learning in bioinformatics [47]. Integration needs no modality-specific step, because all data types, regardless of their origin, become hypervectors that bind, bundle, and compare under the same rules. The technical effort required to add a new modality reduces to the design of its encoder.

Along the scale axis, concrete extensions follow naturally from the framework. First, hierarchical representation within a single macromolecule. A protein, for example, can be encoded as a bundled hypervector of its sequence, secondary structure, and tertiary structure, with each level contributed by its own encoder. Second, extension to other macromolecular complexes, e.g., the replisome, spliceosome, or photosystems, using the same construction applied here to the ribosome. Third, extension to model interacting components using graph encoding strategies [48, 49], e.g., protein/gene interaction networks or metabolic pathways. Each of these extensions requires only the development of an appropriate encoder and distance metric definition, with the tree reconstruction pipeline remaining unchanged. This property motivated the present work, and we plan to explore these extensions in future work.

In conclusion, PhyloHD shows that hyperdimensional computing can serve as a framework for system-level phylogenetic reconstruction. By encoding biological sequences as hypervectors and combining them through algebraic operations, PhyloHD represents each organism as a single hypervector that integrates heterogeneous molecular components without requiring alignment. As a proof of concept, we reconstructed what is, to our knowledge, the first pan-ribosomal Tree of Life, in which integrating ribosomal components generally improved congruence with established taxonomy relative to single components. These results were obtained with a deliberately simple *k*-mer encoder, and reconstruction quality followed the information capacity of the representation throughout. We therefore expect better reconstructions to come from two directions that the framework accommodates without changes to the reconstruction pipeline: encoders designed for phylogenetic signal, and encoders for additional data types and levels of biological organization. PhyloHD is a first step toward phylogenetic inference that treats organisms as integrated systems rather than as collections of individual markers.

## Materials and methods

### Hypervector representation of the ribosome

We represent the ribosome of each organism in our dataset as a hypervector. For this, we propose (1) encoding nucleotides and amino acids based on the IUPAC definitions of degenerate symbols [50], (2) combining these basis hypervectors using *k*-mer encoding to generate a biological sequence hypervector, and (3) combining these into our pan-ribosome hypervector representation (Fig 1). The latter is then our basis for distance computation and phylogenetic tree reconstruction.

### Vector symbolic architectures

Working with HDC first requires choosing a VSA, which defines the high-dimensional vector space H, the operations on that space, how hypervectors are normalized, and how similarity between them is computed. We used the Multiply-Add-Permute (MAP) VSA with three normalization strategies that model different levels of information capacity.

In MAP, hypervectors lie in Z*^D^*, and random hypervectors have elements drawn as Bernoulli(0.5) · 2 − 1. Bundling (⊕) is defined as element-wise addition, binding (⊗) as element-wise multiplication, and permutation (ρ) as circular shifting of the vector. Similarity is measured with the cosine similarity between two vectors [51].

We derive three normalization schemes from MAP to study how information capacity affects the reconstructed trees. An unbounded MAP hypervector can be bipolarized, clamped, or divided by its norm:

- MAP-B (bipolar) thresholds the hypervector at zero, with ties mapped to −1, giving values in {−1, 1};
- MAP-T (ternary) applies the sign function, giving values in {−1, 0, 1};
- MAP-I (integer) divides the hypervector by its Euclidean norm.

Alongside VSA selection, we explored the effect of the hypervector dimensionality (denoted throughout the paper as D) on the reconstruction process, using hypervectors of 1,000, 10,000 and 100,000 elements (denoted as 1K, 10K, and 100K, respectively).

### Encoding biosymbols as hypervectors

To represent a biological sequence as a hypervector, we first encode its building blocks. Each character in a sequence, which we call a biosymbol, is represented by a hypervector that the encoder uses to construct the sequence representation. We use a random encoding with degeneracy based on the IUPAC tables of degenerate symbols [50].

A biosymbol is converted to a hypervector as follows: (i) convert the biosymbol’s alphanumeric character into an integer using a hashing function, (ii) seed a random number generator (RNG) with that integer, (iii) generate a random hypervector of a given dimension with the seeded RNG, and (iv) bind to a biosymbol-type hypervector. For degenerate biosymbols, e.g., N (any nucleotide), we bundle the hypervectors of all characters the biosymbol represents. The result is a set of basis hypervectors used in the subsequent encoding steps.

For RNA sequences, the basis hypervectors represent nucleotides, encoded according to the IUPAC degenerate base representation (Table A in S1 Text).

First, we encode the four canonical nucleotides found in RNA sequences (i.e., A, C, G, and U) with seeded random generation, where the hash of each character seeds the RNG that draws its random bipolar hypervector:

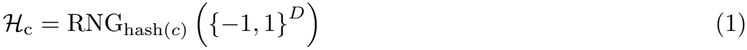

where c is a character, hash: X → Z is a hashing function from the set of characters X to the integers, *D* is the hypervector dimensionality, and RNG is the seeded random number generator.

The one exception is that T and U share a hypervector, so both are generated from the same seed. Sequences of different molecule types can share characters; for example, A denotes both adenine and alanine. To keep them apart when encoding ribosomes, we bind each character hypervector to a random “type” hypervector that identifies the kind of biosymbol. We generate two type hypervectors, one for nucleotides and one for amino acids, and reuse them throughout our encoders.

The final representation of a biosymbol is therefore

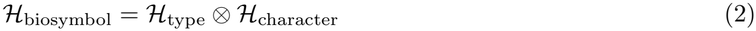

For protein sequences, the basis hypervectors represent amino acids, using an extended vocabulary based on the IUPAC-IUB biochemical nomenclature [52]. The procedure is the same: the 20 canonical amino acids, plus pyrrolysine (O) and selenocysteine (U), the two inserted by stop-codon recoding, are encoded randomly from the hash of each biosymbol, combined to form the degenerate symbols, and bound to the amino-acid type hypervector.

A degenerate biosymbol, i.e., a character that represents more than one state, is the normalized bundle of the hypervectors of the states it represents. For example, N, which stands for any canonical nucleotide, is encoded as

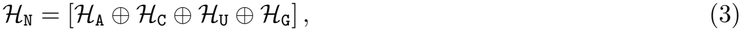

with […] indicating a normalization procedure, e.g., the element-wise sign function of MAP-T.

Since bundling aggregates information, the resulting H_N_ is similar to each of the four canonical nucleotide hypervectors. The amino-acid alphabet has three degenerate symbols, B (Asx, asparagine or aspartic acid), J (Xle, isoleucine or leucine) and Z (Glx, glutamine or glutamic acid), plus X, which stands for any amino acid and is the bundle of all 22.

This procedure generates our set of basis hypervectors ***B***_nt_ and ***B***_aa_ for nucleotides and amino acids, respectively, which the next step uses to encode biological sequences.

The degeneracy tables for both nucleotides and amino acids are given in Table A in S1 Text.

### Encoding sequences

We combine biosymbol hypervectors into sequence hypervectors with an alignment-free strategy based on *k*-mer statistics, a stripped-down version of the GenieHD encoder [44] (Algorithm 1).

The MAP variants are derived from the resulting hypervector H*_S_*: MAP-B thresholds it at zero, MAP-T applies the sign function, and MAP-I divides it by its norm. This extends the original GenieHD algorithm to the MAP VSA while keeping its computational cost.

Each rRNA sequence is encoded directly with this procedure. Because each organism has a set of rProtein sequences, we concatenate them and encode the concatenation. *k*-mers that span the junction between two proteins are kept in the representation and treated as noise.

**Algorithm 1.**
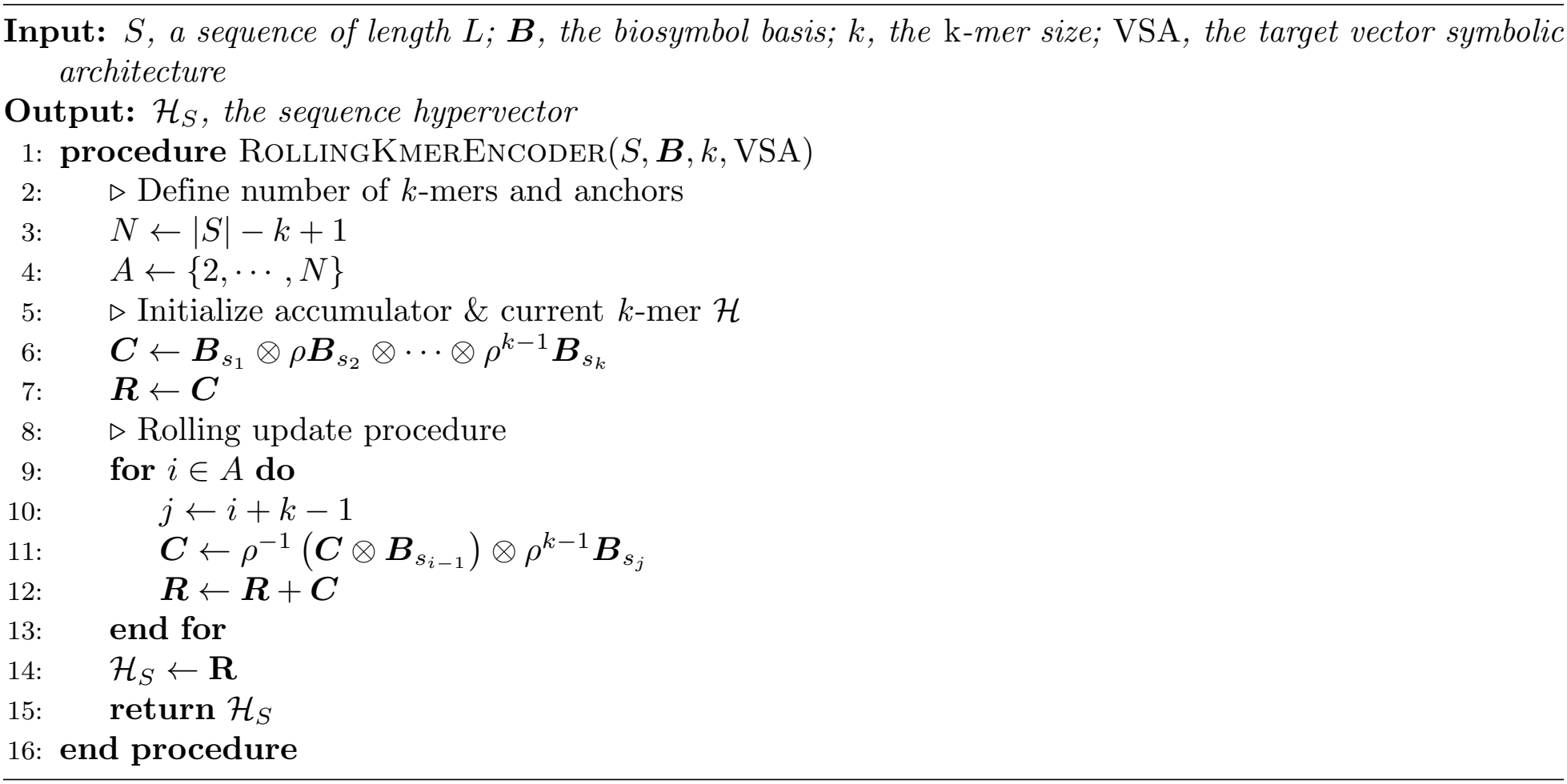
Rolling *k*-mer encoder.

We defined *k*-mer size ramps with equivalent information content for nucleotides and amino acids, assuming that an alphabet of q symbols yields q*^k^* possible *k*-mers (S1 Text). For nucleotides the *k*-mer size ramp is k_nt_ = {7, 9, 12, 16, 21}, and for amino acids the equivalents are approximately k_aa_ = {3, 4, 5, 7, 9}.

### Encoding the ribosome

We combine the rRNA and rProtein hypervectors into a ribosome hypervector with a hash-table encoder [53]. A hash table stores key-value pairs: each entry binds a key hypervector to a value hypervector, and the entries are bundled into one hypervector that represents the whole system. We generate one seeded random key hypervector for each ribosomal component (SSU, LSU and rProteins), reuse these keys for all organisms, and bind each key to the corresponding *k*-mer hypervector.

The ribosome hypervector H_Ribosome_ is then

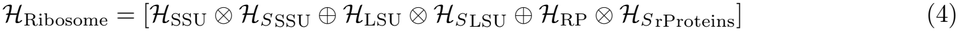

where […] indicates the normalization of the chosen MAP variant, and ⊗ and ⊕ denote binding and bundling, respectively.

### Distance-based phylogenetic tree reconstruction

We reconstruct phylogenetic trees from the ribosome hypervectors with a conventional distance-based protocol.

We first compute the pairwise similarity matrix *S* between all ribosomal hypervectors using cosine similarity [43, 51], which is given by:

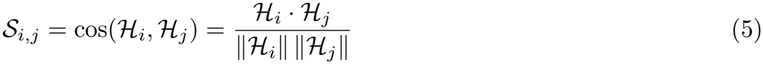

where *H* denotes a hypervector, · is the dot product between vectors, and ∥…∥ is the Euclidean norm of a vector.

We then convert this similarity matrix into a distance matrix *D* in two steps, min-max normalization followed by a log transformation:

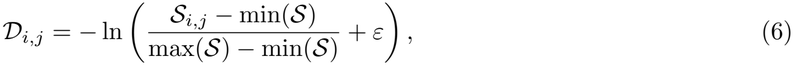

where *S* is the similarity matrix and ε = 2.2 × 10^−16^ keeps the argument of the logarithm positive.

The proposed transformation compensates for concentration of measure in high-dimensional vector spaces [54]. As dimensionality increases, cosine similarities between weakly related hypervectors converge toward the orthogonal expectation of zero. This contraction reduces the dynamic range of pairwise dissimilarities and produces an apparent saturation among distantly related taxa. The natural logarithm expands this compressed region, increasing numerical separation within the distance matrix; the resulting form is analogous to Nei’s standard genetic distance, D = − ln I, where I is a normalized (cosine-type) identity [55]. Unlike Nei’s distance, however, the correction is empirical and does not encode a nucleotide or amino-acid substitution process, evolutionary rate model, or correction for multiple substitutions.

This distance matrix D is then passed to the dynamic neighbor-joining (NJ) algorithm [56] provided in the NeighborJoining.jl Julia package [57].

### Phylogenetic tree space analysis

To study the trees reconstructed across the parameter sweep, we constructed phylogenetic tree spaces [58]. We computed pairwise distances between each set of reconstructed trees resulting from the combination of normalization scheme and hypervector dimensionality, and embedded them in two dimensions to examine how marker sets are arranged in tree space. This analysis tests whether the algebraic structure of the representations survives phylogenetic reconstruction.

Each tree space is built in two steps: (i) calculation of the all-vs-all normalized Robinson–Foulds distance matrix [59] and (ii) embedding in two dimensions by classical multidimensional scaling [60]. Each point is colored based on the ribosome components used at the time of reconstruction following color mixing principles, i.e. primary colors for single component trees, secondary colors for pairwise combinations, and cyan for the three-way combination.

### Branch support analysis

Branch support for PhyloHD trees treats *k*-mers as the unit of observation of the representation. Replicates of each sequence hypervector are generated by sampling the observed *k*-mers of that sequence with replacement [2].

Because computing the *k*-mer hypervectors of a sequence is the most expensive step, we generalized the encoder to (i) compute each *k*-mer hypervector once and (ii) use a weight matrix to generate the bootstrap replicates.

Assigning each *k*-mer hypervector an integer weight generalizes the encoder to

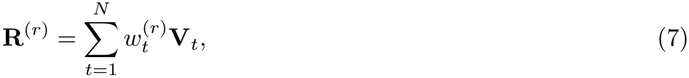

with the observed encoding recovered at **w**^(0)^ = **1** and replicate r ∈ {1,…, *B*} drawn as

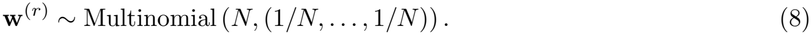

Replicate *r* draws *N k*-mer hypervectors from S with replacement and records how often each was drawn, exactly as an alignment bootstrap draws alignment columns. Because every replicate draws *N* anchors, 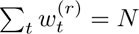 for all *r*, so observed and replicate accumulators share the single majority threshold *H^(r)^* = ***R***^(*r*)^ − ⌊*N*/2⌋.

The accumulator is linear in the weights and the *k*-mer hypervectors do not depend on r. Collecting the anchors as columns of **V** ∈ {−1, 1}*^D^*^×^*^N^* and the weight vectors as columns of a weight matrix 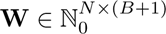, all B + 1 encodings are a single matrix product,

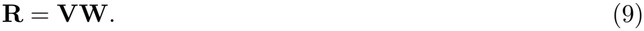

Pseudocode for the implementation of the bootstrapped rolling *k*-mer encoder is given in Algorithm A in S1 Text.

To compute branch support, we apply the bootstrapped rolling *k*-mer encoder to every organism, build the observed NJ tree from the hypervectors in ***R***^(0)^, and build one NJ tree for each replicate *r* = 1,…, *B*. IQ-TREE (version 2.4.0 [61]) then maps the replicate trees onto the observed tree to compute support values. We set *B* = 100 and report support as integers in [0, 100].

These support values measure how the topology responds to changes in the sampled *k*-mer composition. The procedure differs from an alignment bootstrap in two ways. First, it resamples each organism and molecule independently because the sequences share no coordinate system. Each replicate perturbs every taxon separately instead of applying one common subsample. Second, consecutive *k*-mer anchors overlap by *k* − 1 characters, so they are not independent observations. The resampling distribution does not model this correlation. Support values from this procedure are internal consistency measures and are not numerically interchangeable with alignment-bootstrap support.

### Dataset construction

To validate PhyloHD, we curated a dataset of ribosomal components (rRNA genes and ribosomal proteins) across diverse organisms by cross-referencing SILVA [62] for rRNA and UniProt [63] for ribosomal proteins.

We downloaded SILVA SSU and LSU Ref NR 99 datasets (release 138.2), filtered out unidentified, unclassified, metagenomic, mitochondrial (“;Mitochondria;”), chloroplastic (“;Chloroplast;”), and uncertain (“Incertae Sedis;”) entries, intersected the datasets by accession, and compiled FASTA files. Accession codes were mapped to NCBI Taxonomy IDs using SILVA mapping files, forming the “Pan-ribosomal SILVA” dataset.

Taxonomic classifications were fetched from NCBI Taxonomy [64] on 2026-07-06 using NCBITaxonomy.jl [65] and mapped to the major ranks. For duplicate Taxonomy IDs, we retained the entry with the most ribosomal proteins.

Ribosomal proteins were retrieved from UniProt for each Taxonomy ID using (taxonomic_id:<ID>) AND (keyword:KW-0689) AND (go:0003735) AND (protein_name:ribosomal). We then kept only entries whose protein name identifies a ribosomal protein (regular expression [Rr]ibosomal.*protein ([buea]?\w+)). Organisms with fewer than 10 ribosomal proteins were excluded from both datasets, yielding the “Pan-ribosomal UniProt” dataset.

UniProt coverage of Archaea is sparse relative to Bacteria, so archaeal entries were supplemented from the COG2024 database [66]. For archaeal Taxonomy IDs still missing SSU or LSU records, the corresponding assemblies were downloaded and rRNA extracted with barrnap --kingdom arc [67], keeping the longest 16S and 23S sequence per organism.

Following Hug et al. [39], we kept a single organism per genus, the one with the most records (SSU + LSU + rProteins). A genus was kept only if that organism had at least one SSU record, at least one LSU record, more than nine ribosomal-protein records, and a resolvable phylum and genus. This yields the final “Pan-ribosomal” dataset.

We described the dataset by organism count and by the numbers of SSU, LSU, and ribosomal protein sequences per organism, grouped by major taxonomic ranks (domain, phylum, class; Fig A in S1 Text).

### Reconstruction evaluation

We evaluated PhyloHD reconstructions by their congruence with NCBI Taxonomy and by their branch support.

Reconstruction quality is scored by the proportion of organisms that sit in a correctly recovered clade. For a tree T and an assignment of leaves to groups at a given rank, a group g is recovered when its members occupy exactly one side of the bipartition induced by some edge of T, and each recovered group contributes its size:

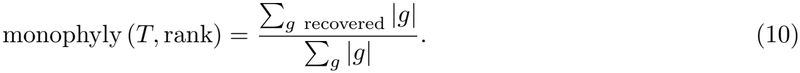

Scores are computed at the domain, kingdom, phylum, class and order ranks against NCBI Taxonomy. Groups spanning one leaf or every labeled leaf are clades of any topology and count as recovered; leaves with no assignment at a given rank are excluded from both the numerator and the denominator. Weighting by group size keeps groups with a single organism, which are clades in any tree, from inflating the score.

Eq (10) is not robust to individual leaf displacements. A single taxon moving outside its expected group, which could result from a rogue taxon, long-branch attraction, or a mislabeled sequence, removes the whole group’s contribution to the score.

The complementary measure charges leaves rather than groups. Each taxonomic rank defines a set of expected groups, and each node of *T* defines an observed clade, the leaves below it. For an expected group *g*, let *c*^∗^(*g*) be its closest observed clade, the one that differs from *g* in the fewest leaves. The group is scored by the size of the symmetric difference between the two,

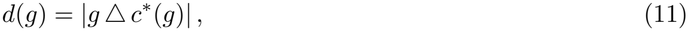

that is, the expected members missing from the observed clade plus the observed members that were not expected. A group recovered exactly as a clade scores zero. The tree is scored by Σ_*g*_*d*(*g*), which we report directly and on a [0, 1] scale as

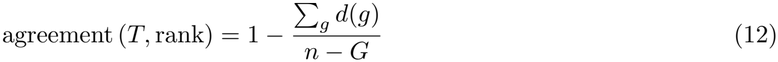

for *G* disjoint expected groups covering n labeled leaves. The denominator is an upper bound: every single leaf is an observed clade, so matching g to one of its own members gives *d*(*g*) ≤ |*g*| − 1, and the sum cannot exceed *n* − *G*. A single misplaced leaf now costs one or two rather than a whole group: one as a missing member of its expected group, and one more if it lands inside another group’s clade and appears there as unexpected.

The two metrics answer different questions and can disagree in direction. Eq (10) counts groups recovered exactly; Eq (12) counts organisms out of place. A reconstruction that gets many small phyla exactly right while scattering a large one scores well on the first and badly on the second, and the reverse also occurs.

Both are reported in Results; Eq (12) is the one used for ranking what we consider the most congruent reconstructions.

### Baseline comparison

As a reference, we built trees by aligning sequences with MAFFT (version 7.526 [68]) and inferring trees with FastTree (version 2.2.0 [69]); the commands are given in S1 Text. This MSA-based protocol was applied only to the rRNA markers. We compared these MSA trees with PhyloHD reconstructions using the normalized quartet distance [70].

## Supporting information

**S1 Text. Supplementary methods, figures and tables.** Normalization schemes of the MAP variants; derivation of the *k*-mer size ramps; IUPAC degeneracy tables (Table A); MSA control protocol; bootstrapped rolling *k*-mer encoder (Algorithm A); reconstruction parameter grid (Table B); pan-ribosomal dataset description (Fig A); tree-space metrics (Tables C–F); branch-support summaries (Tables G–J); and *k*-mer encoder benchmark (Fig B).

## Notes

### Competing Interest Statement

The authors have declared no competing interest.

